# Three-dimensional structural analysis of vitrified microtubules using optimum bright-field scanning transmission electron microscopy

**DOI:** 10.64898/2026.12.13.772766

**Authors:** Satoko Toyama, Xuguang Jiang, Yuya Asano, Takehito Seki, Masahide Kikkawa, Naoya Shibata

## Abstract

Scanning transmission electron microscopy (STEM), which allows simultaneous acquisition of multiple imaging and spectroscopic signals at sub-ångström resolution, could enable high-resolution structural analysis of biological specimens together with their composition and electronic states. However, its use for cryogenic structural analysis of biological macromolecules remains limited. Optimum bright-field (OBF) STEM linearly and non-iteratively reconstructs a phase-contrast image from segmented-detector signals using frequency-dependent weighting that maximizes the signal-to-noise ratio. This OBF method enables low-dose imaging in real time and therefore has potential for single-particle analysis of biological specimens, which requires large datasets. Here, we evaluated cryogenic OBF-STEM for three-dimensional structural analysis using microtubules with and without bound kinesin. Single-scan OBF-STEM images resolved the protofilament periodicity of the microtubules. Our two-dimensional class averages revealed the ∼4-nm axial repeat of tubulin monomers and, for kinesin-decorated microtubules, the ∼8-nm repeat of bound kinesin. Our three-dimensional reconstruction of 13-protofilament kinesin-decorated microtubules was used to locate the seam position from the lattice of periodic kinesin densities. By applying symmetry expansion followed by focused refinement, we obtained a 15-Å map of a protofilament segment with bound kinesin, into which atomic models of α- and β-tubulin and the kinesin motor domain were docked. The achieved resolution lay within the calculated OBF signal-to-noise-ratio transfer range, and multislice simulations reproduced the main experimental contrast features. These results demonstrate that cryogenic OBF-STEM images retain sufficient information for three-dimensional reconstruction of a biological macromolecular assembly and provide a basis for STEM-based single-particle analysis.

## 1. Introduction

Microtubules (MTs) are hollow cylindrical components of the cytoskeleton, ∼25 nm in outer diameter, whose walls consist of protofilaments formed by head-to-tail association of α/β-tubulin heterodimers [1]. Most MTs contain a seam, a lateral contact at which α-tubulin faces β-tubulin of the neighboring protofilament; the seam breaks the helical symmetry of the lattice and therefore poses an additional challenge for alignment and three-dimensional reconstruction [2,3]. Cryo-EM analyses of kinesin–MT complexes have revealed how kinesin motor domains recognize their binding sites on tubulin and move along MTs through nucleotide-dependent conformational changes [4–7], and high-resolution cryo-EM structures of MTs and kinesin–MT complexes have been determined [8–10]. These well-established reference structures, together with dedicated processing workflows that account for the seam [3], make MTs and kinesin–MT complexes suitable specimens for evaluating new electron microscopy approaches. Scanning transmission electron microscopy (STEM) forms an image by scanning a focused electron probe across the specimen and by recording transmitted or scattered electrons at each probe position. With aberration correction, STEM routinely achieves sub-ångström spatial resolution in materials applications [11,12]. In contrast to the parallel illumination used in conventional transmission electron microscopy (TEM), STEM also allows flexible detector geometries, simultaneous acquisition of multiple images in a single scan, and combination with local spectroscopic techniques such as energy-dispersive X-ray spectroscopy (EDS) and electron energy-loss spectroscopy (EELS) [13,14]. Recently, advances in segmented and pixelated detectors have enabled low-dose STEM phase-contrast imaging of vitrified biological specimens. Integrated differential phase contrast (iDPC) STEM, electron ptychography and tilt-corrected bright-field (tcBF) STEM have each been used for three-dimensional reconstruction of biological macromolecules, demonstrating the feasibility of STEM-based cryogenic single-particle analysis (SPA) [15–18].

Because biological specimens are highly sensitive to electron irradiation and SPA requires large numbers of images, a practical cryo-STEM method must extract structural information efficiently from a limited electron dose while keeping acquisition time, data volume and computational cost manageable. Four-dimensional STEM approaches, such as ptychography and tcBF-STEM, record a full two-dimensional diffraction pattern at each probe position. This preserves rich scattering information and allows flexible post-acquisition processing. However, because each image is recorded as a four-dimensional dataset, the data volume per image is very large. Fast image acquisition therefore demands high detector frame rates and data-transfer rates, and the subsequent processing incurs a high computational cost. Optimum bright-field (OBF) STEM offers a complementary strategy in which signals from a segmented or pixelated detector are combined using frequency-dependent filters designed to maximize the signal-to-noise ratio (SNR) under the weak-phase-object approximation [19]. Implemented with a segmented detector, OBF-STEM records only a small number of channel images (eight in this study) instead of a whole diffraction pattern at each probe position. This permits fast scanning with short dwell times (a few microseconds or less), which may reduce the drift and beam-induced motion integrated into each image [18]. The final image is obtained by a linear, non-iterative operation that can be performed in real time in synchronization with the electron beam scan. Because SPA often requires the acquisition and processing of a very large number of images, obtaining the reconstructed images in real time, without storing four-dimensional datasets or performing iterative reconstruction, is a particular advantage of OBF-STEM for SPA workflows.

To date, OBF-STEM has been applied mainly to low-dose atomic-resolution imaging of electron-beam-sensitive inorganic materials [19,20]. Whether OBF-STEM images of unstained biological macromolecules in vitreous ice retain sufficient information for three-dimensional reconstruction has not been established. Here, we evaluated the feasibility of cryogenic OBF-STEM using MTs with and without bound kinesin as model specimens. We examined the structural information retained in single-scan OBF images, radiation damage upon repeated scanning, two-dimensional classification and seam-aware three-dimensional reconstruction, and interpreted the results using calculated OBF transfer functions and multislice image simulations.

## 2. Materials and methods

### 2.1. Sample preparation

Tubulin was purified from porcine brain and polymerized into paclitaxel-stabilized MTs as described previously [5]. The motor domain of *Caenorhabditis elegans* OSM-3 (residues 1–359; NCBI accession NP_001367796.1) with a C-terminal 6×His tag was expressed from a pET-21a vector and purified as described previously [21]. To form kinesin–MT complexes, MTs (2 µM tubulin) and OSM-3 (10 µM) were mixed in a buffer containing 20 µM paclitaxel and 2 mM AMP-PNP, which stabilizes kinesin binding, and incubated at room temperature for 10 min. MTs without kinesin were prepared under otherwise identical conditions.

### 2.2. Cryo-grid preparation

Cryo-EM grids were prepared as described previously, with minor modifications [22]. Aliquots (3 µL) of MTs or kinesin–MT complexes were applied to Quantifoil R1.2/1.3 copper grids (300 mesh). After blotting for 4 s (blot force, 20) at 22 °C and 100% humidity, the grids were plunge-frozen in liquid ethane using a Vitrobot Mark IV (FEI) and stored in liquid nitrogen until observation.

### 2.3. Cryo-OBF-STEM imaging

Cryo-STEM observations were performed on a CRYO ARM 300 II microscope (JEOL Ltd., Tokyo, Japan) operated at 300 kV and equipped with an eight-segment annular all field detector (SAAF Octa; JEOL Ltd.) (Fig. 1A). The convergence semi-angle *α* was 0.9 mrad, and the camera length was adjusted so that the edge of the bright-field disk approximately coincided with the outer edge of the detector. OBF images were recorded with a focused probe. Focusing was performed on an area adjacent to the imaging area, and each imaging area was then scanned only once. The depth of field (λ/α² ≈ 2.4 µm; Supplementary Table S1) was much larger than the ice thickness, so that the specimen was in focus throughout its thickness. Images of MTs without and with kinesin (2048 × 2048 pixels) were acquired with a pixel size of 1.22 Å, a probe current of approximately 18 pA and a dwell time of 2 µs/pixel (approximately 8 s per frame), corresponding to an electron dose of approximately 150 e⁻/Å² per frame. This dose was chosen on the basis of the assessment of radiation damage described in Section 2.5. In total, 29 and 119 micrographs were used for the processing of MTs without and with kinesin, respectively. The repeated-scan images of MTs without kinesin shown in Supplementary Fig. S1 (Section 2.5) were recorded in a separate session at a pixel size of 1.63 Å (field of view, 334 nm) under otherwise identical conditions, corresponding to an electron dose of approximately 85 e⁻/Å² per frame.

**Fig. 1.**
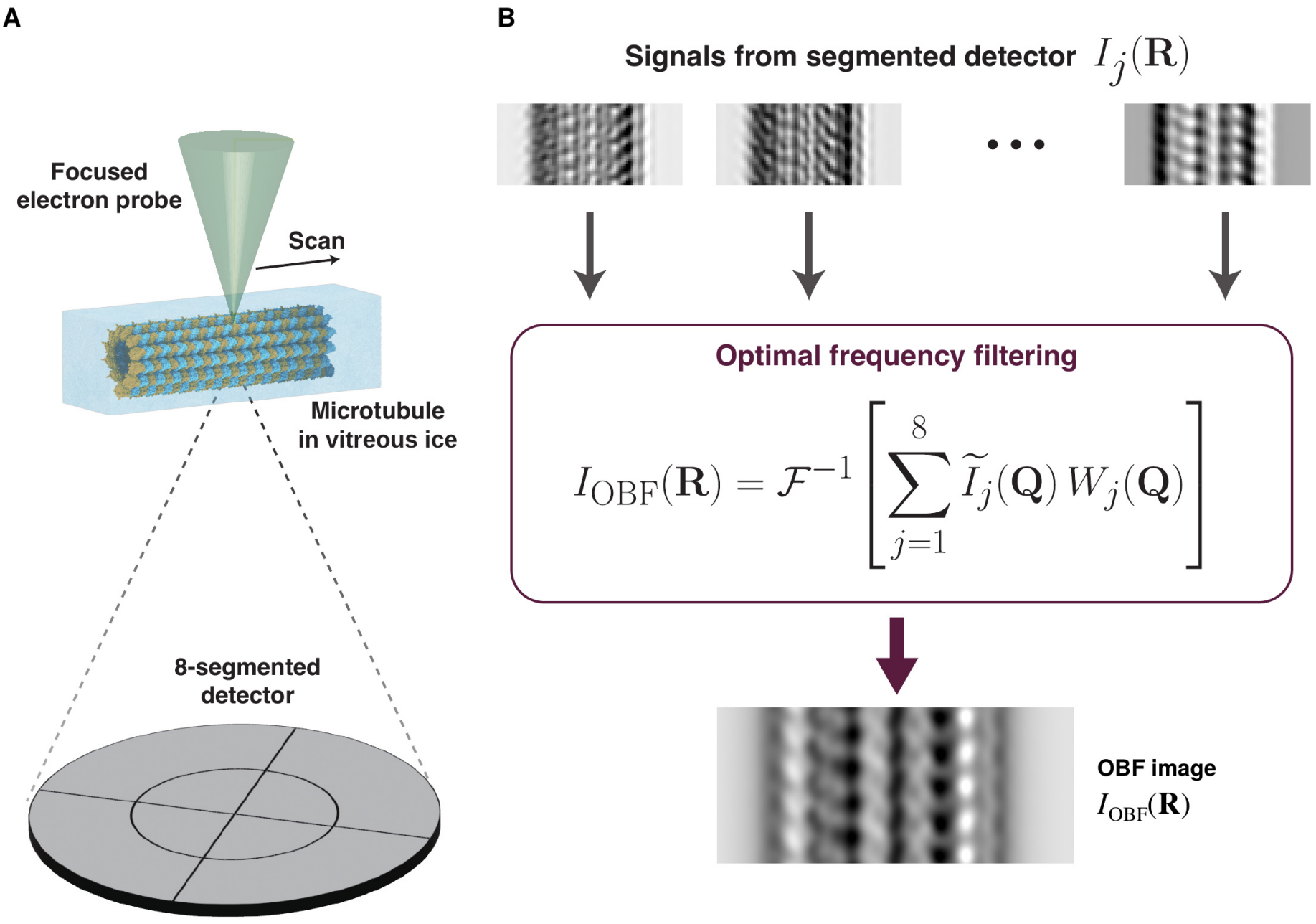
Cryogenic OBF-STEM imaging and image reconstruction. (A) A focused electron probe is raster-scanned over a microtubule embedded in vitreous ice, and transmitted electrons are detected simultaneously by the eight segments of the SAAF Octa detector. The camera length is adjusted so that the edge of the bright-field disk approximately coincides with the outer edge of the detector. (B) OBF image reconstruction. The image recorded by the *j*th segment, *I*_j_(**R**), is Fourier transformed to *Ĩ*_j_(**Q**) and multiplied by the frequency-dependent optimum filter *W*_j_(**Q**); the weighted signals from all segments are summed and inverse Fourier transformed to obtain the OBF image *I*_OBF_(**R**). The segment and OBF images shown are from the noise-free multislice simulation (Section 2.7).

OBF images were reconstructed from the eight simultaneously acquired segment images using SAAF Center software (JEOL Ltd.) (Fig. 1B). The OBF image is given by

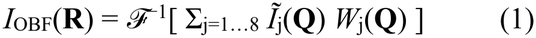

where **R** and **Q** are the real-space and spatial-frequency coordinates, *Ĩ*_j_(**Q**) is the Fourier transform of the image *I*_j_(**R**) recorded by the *j*th segment, *W*_j_(**Q**) is the corresponding optimum filter, and ℱ^−1^ denotes the inverse Fourier transform. Following Ooe et al. [19], the filters are given by

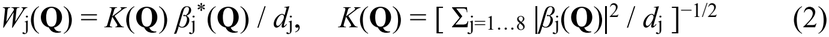

where *β*_j_(**Q**) is the phase contrast transfer function of the *j*th segment under the weak-phase-object approximation, calculated from the optical conditions and the detector geometry, and *d*_j_ is the background intensity of the *j*th segment. Under the shot-noise model, these filters maximize the SNR at each spatial frequency within the transfer band. The common factor *K*(**Q**) gives uniform noise power within this band [19].

### 2.4. Calculation of OBF signal-to-noise-ratio transfer functions

Radially averaged OBF SNR transfer functions (SNRTFs), i.e., noise-normalized phase contrast transfer functions, were calculated following the theoretical framework of Ooe et al. [19] for an accelerating voltage of 300 kV, the segmented-detector geometry shown in Fig. 1A, and convergence semi-angles of 0.3, 0.5, 0.9 (experimental value) and 3.0 mrad. For each semi-angle, the camera length was optically adjusted so that the edge of the bright-field disk coincided with the outer edge of the detector. The remaining optical parameters were matched to the experimental conditions, except that lens aberrations were neglected: the phase shift due to spherical aberration (*C*_s_ = 2.7 mm) at the edge of the probe-forming aperture is only ∼1.4 × 10⁻³ rad at 0.9 mrad and ∼0.17 rad even at 3.0 mrad, well below the π/4 tolerance.

### 2.5. Assessment of radiation damage

To determine a tolerable electron dose at which the MT structure is preserved, radiation damage was evaluated by scanning the same area containing MTs without kinesin four times consecutively at a pixel size of 1.63 Å (Section 2.3). The four scans are shown in Supplementary Fig. S1. For each scan, the power spectrum of the entire micrograph was calculated after apodization with a Hann window, and the power in an angular sector (±8°) along the equatorial direction of the MTs was divided by the power at the same spatial frequencies in the other directions to evaluate the equatorial reflections arising from the periodic MT structure. To compare the scans, the radial profiles of the sector and off-sector power were each averaged over (6.7–5.0 nm)^−1^, the spatial-frequency range containing the equatorial reflections, and their ratio was calculated. With approximately 85 e⁻/Å² per scan, the cumulative doses after the second, third and fourth scans were approximately 170, 255 and 340 e⁻/Å², respectively.

### 2.6. Image processing and three-dimensional reconstruction

Image processing was performed in RELION 5.0 [23,24] combined with the Microtubule RELION-based Pipeline (MiRP, version 2) [3].

The start and end points of 321 kinesin-decorated MTs in 119 micrographs were picked manually, and overlapping segments were extracted at intervals of 82 Å in boxes of 490 pixels (598 Å) and downscaled to 108 pixels (5.54 Å/pixel), yielding 2865 segments. The tube outer diameter was set to 390 Å, and bimodal priors were used for the in-plane rotation angle. Segments of MTs without kinesin (1066 segments from 29 micrographs) were extracted in the same manner. Reference-free two-dimensional classification was performed for each dataset (three and five classes, respectively).

For the kinesin-decorated dataset, the protofilament number and seam position of each MT were determined with MiRP as described [3]: protofilament numbers were assigned by supervised three-dimensional classification against synthetic 11–16-protofilament references followed by voting within each MT (confidence ≥75%), and the seam position of the 13-protofilament (13PF) MTs was determined by classification against seam references followed by voting (confidence ≥50%). Segments of MTs that met these criteria (859 segments from 84 MTs) were re-extracted with the refined alignment parameters in boxes of 492 pixels (600 Å). Subsequent processing was performed in cryoSPARC v5.0.2 [25]. The 859 segments were imported with their alignment parameters and downsampled to 100-pixel boxes (6.00 Å/pixel). A pixel size of 6.00 Å was chosen to reduce the computational cost while retaining most of the spatial frequencies within the theoretical OBF transfer band. Refinement using a finer pixel size of 4.00 Å did not substantially improve the resolution, indicating that the reconstruction was not primarily limited by pixel sampling. A C1 map that preserved the seam was obtained by local refinement (rotation search extent, 8°; shift search extent, 4 Å; initial low-pass filter, 10 Å). Essentially as described by Cook et al. [26], the segments were then symmetry-expanded over the 13 protofilaments with the helical parameters of the 13-protofilament lattice (twist, −27.688°; rise, 9.307 Å; 13 copies), yielding 11,167 sub-particles, which were locally refined with the same parameters to obtain a symmetrized map. Finally, focused local refinement with the same parameters and a mask covering three αβ-tubulin dimers and their bound kinesin motor domains on protofilament 7, opposite the seam, yielded the final map. Local resolution was estimated, and the final map was locally filtered, in cryoSPARC with default settings.

Spatial resolution was assessed by the gold-standard Fourier shell correlation (FSC) between independently refined half-maps, with automatically tightened masks for the C1 and symmetrized maps and the refinement mask for the focused map; the effect of masking was corrected by high-resolution noise substitution [27], and the nominal resolution was determined from the corrected FSC at the 0.143 criterion [28]. The processing workflow and the viewing-direction distributions are shown in Supplementary Fig. S4.

Atomic models of porcine α- and β-tubulin and of the OSM-3 motor domain (residues 1–359) were built from their amino acid sequences by homology modeling with SWISS-MODEL [29], using the KIF1A–tubulin complex (PDB 2HXF) [6] as a template. Three copies of the resulting complex were docked as rigid bodies into the final map in UCSF ChimeraX [30] (Fig. 4C). Because of the limited resolution, the model was not refined against the map; only minor manual adjustments were made in Coot [31] to reduce geometric outliers of the homology model. Model geometry and model–map agreement were assessed with Phenix [32] and MolProbity [33] (Supplementary Table S1).

### 2.7. Multislice image simulations

Multislice STEM simulations were performed with abTEM version 1.0.6 [34] using an atomic model of a 13PF MT without kinesin, built on the basis of the cryo-EM map of a 13PF GMPCPP-stabilized MT (EMD-6355) [9] with tubulin coordinates from PDB 5SYF [35]. The specimen potential was sampled at 0.08 Å with a slice thickness of 1 Å, and the total specimen thickness along the beam was 300 Å. The accelerating voltage was 300 kV, the convergence semi-angle was 0.9 mrad, and the probe was focused on the specimen mid-plane. As in the SNRTF calculations (Section 2.4), lens aberrations were neglected. An area of 220 × 430 Å was scanned with a step equal to the Nyquist sampling interval of the probe (∼5.5 Å). The intensities incident on each segment were integrated at each probe position, and the eight resulting images were reconstructed into OBF images using in-house code and interpolated to 0.55 Å/pixel for display. For the images in Figs. 1B and 5 and Supplementary Fig. S5, one axial repeat of the noise-free detector signals (15 probe positions, 82.5 Å) was tiled ten times along the MT axis to give an axially periodic data set 825 Å long, and the signals were convolved with a Gaussian of 15 Å full width at half maximum (FWHM) to account for the finite effective source size. These signals were reconstructed into OBF images as above, either without noise (infinite dose; Figs. 1B and 5A) or after addition of Poisson noise for electron doses of 50–5000 e⁻/Å², with the number of electrons per probe position given by the dose multiplied by the scan-pixel area (30.3 Å²). Vitreous ice and radiation damage were not included in the model. To compare simulated and experimental images, the ratio of MT wall contrast to background noise was measured in 220-Å-long straightened segments low-pass filtered to 20 Å, as the difference between the maximum and minimum of the axially averaged profile within 14 nm of the MT axis divided by the standard deviation of the background 14–20 nm from the axis after subtraction of the axial average; simulated images were resampled to the experimental pixel size (1.22 Å) for this analysis.

### 2.8. Map analysis and figure preparation

Micrographs are displayed after Gaussian low-pass filtering in Fourier space (cut-off defined as 50% amplitude at the resolution stated in each legend) with linear contrast scaling between the 0.5th and 99.5th intensity percentiles. Power spectra are displayed on a logarithmic scale after Gaussian smoothing (σ = 1.5 pixels). All images are displayed without interpolation. To examine the periodicity in a single image, a picked MT was resampled along its picked axis (straightened) by bilinear interpolation. Axial periodicities of two-dimensional class averages were measured from the power spectra of the class averages along the MT axis.

Isosurface renderings (Fig. 4; Supplementary Fig. S4) were produced in UCSF ChimeraX version 1.9 [30] with orthographic projection, at the original voxel size (6.00 Å) without additional filtering, with one level of surface-mesh subdivision and ambient-occlusion lighting (ChimeraX soft lighting); disconnected surface fragments smaller than 25 Å were hidden. The C1 and symmetrized maps are shown at contour levels of 0.33 and 0.32 (2.7σ), at which neighboring kinesin densities were separated, and the final map at 0.2, at which the map enclosed 90% of the atoms of the docked model. In the C1 map, surface vertices were colored with a Python script run in ChimeraX according to their positions: vertices more than 13.6 nm from the helical axis, beyond the radial density minimum between tubulin and kinesin, were assigned to kinesin. To assign α- and β-tubulin, the map was resampled on cylindrical surfaces at the tubulin (9.2–11.8 nm) and kinesin (14–17.5 nm) radii, and for each protofilament the axial position of the ∼8.5-nm kinesin periodicity within the central 19 nm of the map was determined by Fourier analysis along the protofilament. On each protofilament, the tubulin monomer centered 0.84 nm towards the plus end from the kinesin density, as in the docked model, was assigned as β-tubulin and the adjacent monomer towards the minus end as α-tubulin. Protofilaments were numbered 1–13 counterclockwise when viewed from the minus end, starting next to the seam; the seam was located between the pair of adjacent protofilaments whose axial kinesin offset deviated from that of the B-type lattice by approximately half a dimer repeat. The final map was colored according to the chain of the nearest atom of the docked model within 1.4 nm; density further from the model, originating from neighboring protofilaments within the refinement mask, was left uncolored. Microtubule polarity was determined from the docked model, in which β-tubulin lies on the plus-end side of α-tubulin within each dimer.

## 3. Results

### 3.1. Low-dose OBF-STEM imaging of microtubules in vitreous ice

Representative single-scan OBF-STEM images of MTs without and with kinesin are shown in Fig. 2. Unstained MTs embedded in vitreous ice were visible in the single-scan micrographs (Fig. 2A, E) and in the straightened views of single MTs (Fig. 2B, F). The equatorial amplitude profiles of the straightened MTs showed a peak at (5.7 nm)^−1^ for MTs both without and with kinesin, attributable to the projected arrangement of protofilaments (Fig. 2C, G), and equatorial reflections of MTs were visible in the power spectra of the entire micrographs (Fig. 2D, H). Repeated scanning of the same area progressively weakened the periodic structure of MTs (Supplementary Fig. S1). The ratio of equatorial to off-axis power averaged over (6.7–5.0 nm)^−1^ was 2.5 in the first scan and 1.7 in the second scan (cumulative dose, ∼170 e⁻/Å²), indicating that the equatorial reflections of MTs were weakened but still clearly above the background after two scans. In the third and fourth scans (∼255 and 340 e⁻/Å²), the ratio decreased to 1.1, and the reflections were barely distinguishable from the background (Supplementary Fig. S1B, C). On the basis of this result, MTs without and with kinesin were imaged in a single scan at the dose condition of ∼150 e⁻/Å² (Section 2.3), a dose below the cumulative dose of two scans at which the periodic structure was still retained.

**Fig. 2.**
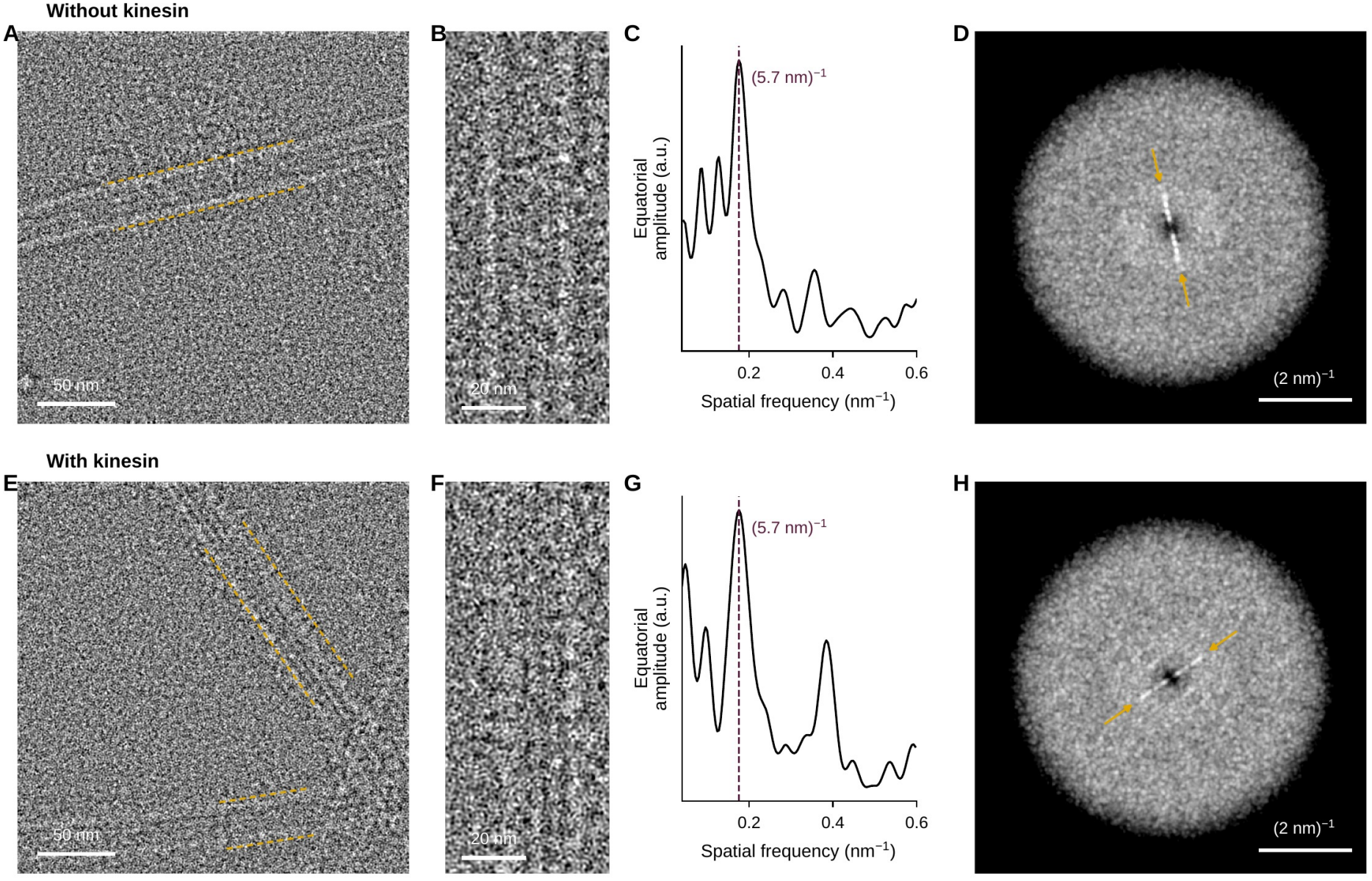
Single-scan OBF-STEM images of microtubules without and with kinesin. (A–D) Microtubules without kinesin. (E–H) Kinesin-decorated microtubules. (A, E) Entire micrographs (2048 × 2048 pixels; pixel size, 1.22 Å; dwell time, 2 µs/pixel; dose, ∼150 e⁻/Å²), Gaussian low-pass filtered to 15 Å for display. In (A), dashed lines mark the microtubule shown in (B); in (E), they mark the manually picked microtubules, including the one shown in (F). Scale bars, 50 nm. (B, F) Straightened views of single microtubules, low-pass filtered to 12 Å. Scale bars, 20 nm. (C, G) Equatorial amplitude profiles of the Fourier transforms of the straightened microtubules in (B) and (F), both showing a peak at (5.7 nm)^−1^ arising from the projected protofilament arrangement. (D, H) Power spectra of the entire unfiltered micrographs, displayed on a logarithmic scale. Arrows indicate the equatorial reflections of the microtubules in (B) and (F). Scale bars, (2 nm)^−1^.

### 3.2. Two-dimensional classification

Two-dimensional class averages of MTs without kinesin (1066 segments) and with kinesin (2865 segments) are shown in Fig. 3A and B. In both datasets, the class averages resolved the MT walls and a regular axial lattice, and the kinesin-decorated classes additionally showed periodic densities protruding from the MT walls. Axial intensity profiles and population-weighted axial power spectra of the class averages revealed a periodicity of ∼4.3 nm in MTs without kinesin, corresponding to the spacing of tubulin monomers along a protofilament, and a dominant periodicity of ∼8.5 nm in kinesin-decorated MTs, corresponding to one kinesin motor domain per αβ-tubulin dimer (Fig. 3C, D). These periodicities were much more clearly resolved in the class averages than in individual single-scan images.

**Fig. 3.**
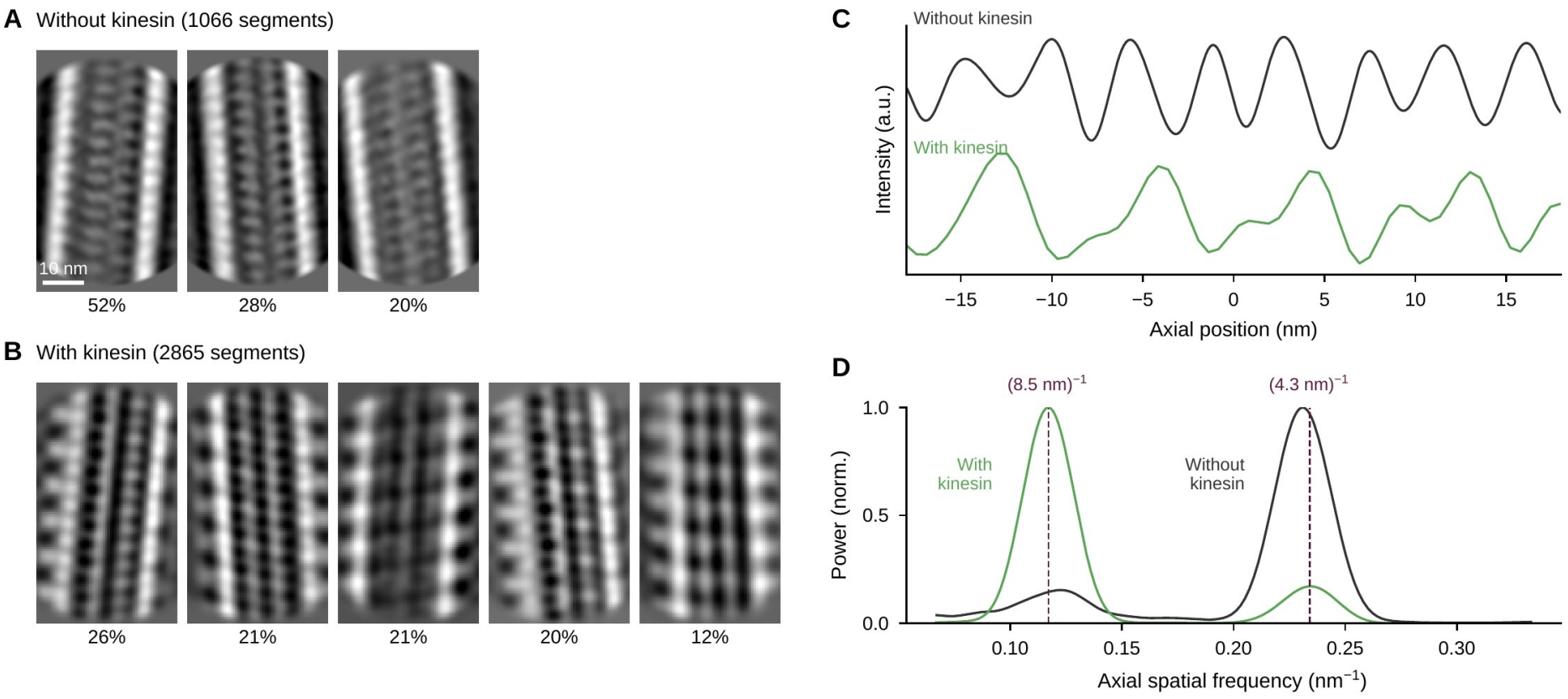
Two-dimensional class averages of microtubules without and with kinesin. (A, B) Class averages of microtubules without kinesin (1066 segments, three classes) and with kinesin (2865 segments, five classes), ordered by class population (percentages). The microtubule axis is vertical. Scale bar, 10 nm. (C) Axial intensity profiles, taken at the microtubule wall, of the most populated class in (A) (black) and (B) (green), after subtraction of a second-order polynomial background. (D) Population-weighted axial power spectra of the class averages, showing the ∼4.3-nm tubulin monomer repeat and, for kinesin-decorated microtubules, the ∼8.5-nm repeat of bound kinesin.

**Fig. 4.**
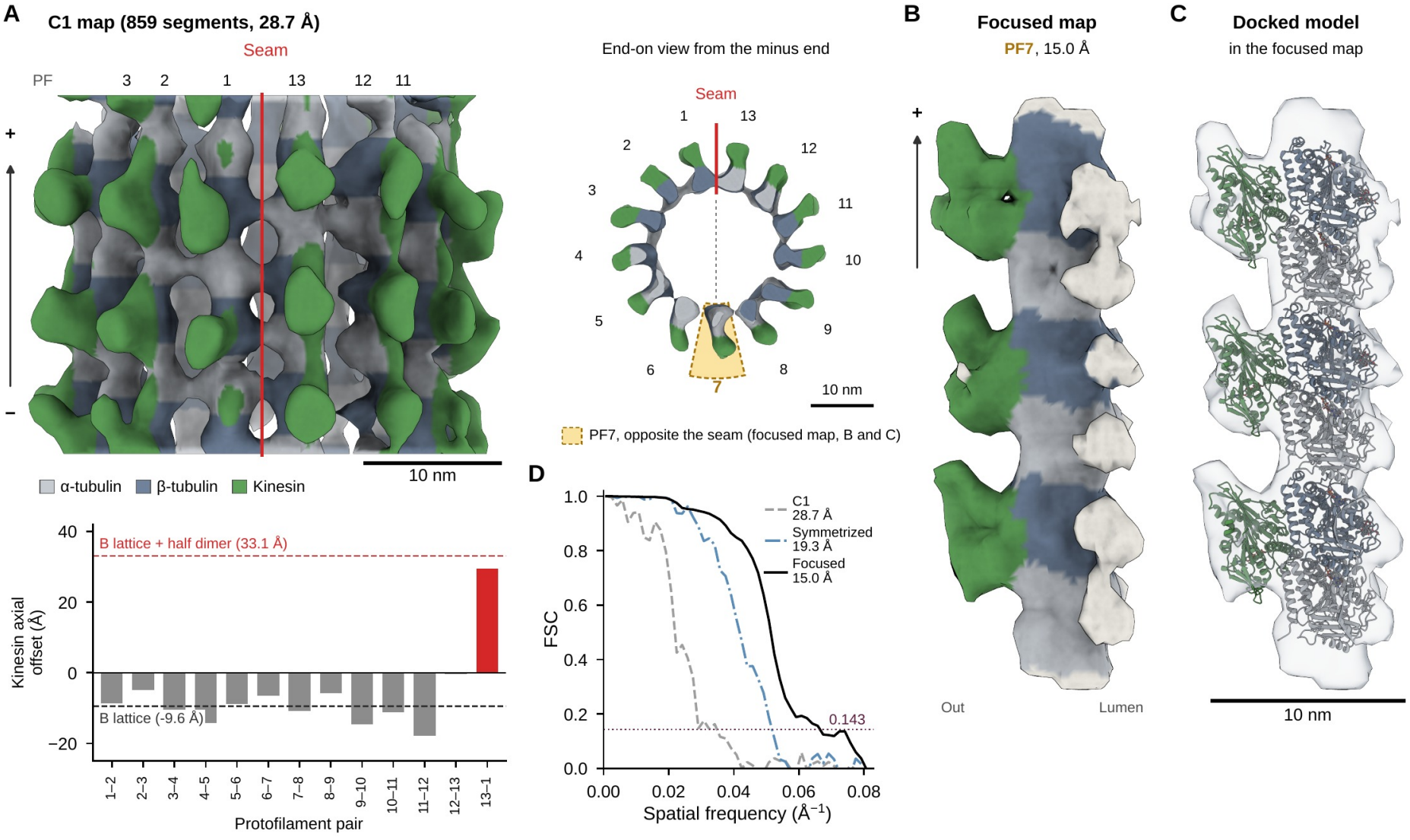
Three-dimensional reconstructions of kinesin-decorated microtubules. (A) Upper left, C1 map reconstructed from 859 segments (28.7 Å; central 26 nm along the helical axis), viewed facing the seam (red line) with the plus end up, and rendered as an isosurface in UCSF ChimeraX (contour level, 0.33). Protofilament numbers are indicated above the map. Upper right, end-on view of a central 8.4-nm-thick slab of the same map from the minus end, rotated so that the seam is at the top; protofilament 7, opposite the seam, on which the refinement in (B) and (C) was focused, is shaded. Densities more than 13.6 nm from the helical axis are colored as kinesin (green); on each protofilament, the tubulin monomer on the plus-end side of the kinesin density is colored as β-tubulin (dark gray) and the adjacent monomer as α-tubulin (light gray) (Section 2.8). Lower left, axial offset of the kinesin densities between neighboring protofilaments (positive towards the minus end). The dashed lines indicate the mean offset of the 12 B-lattice pairs and the value expected at the seam (mean offset plus half a dimer repeat). (B) Final map of three αβ-tubulin dimers and their bound kinesin motor domains on protofilament 7, obtained by focused refinement and local filtering (15.0 Å), viewed from the side with the outer surface to the left and the plus end up (contour level, 0.2). The map is colored according to the nearest chain of the docked model in (C); density from neighboring protofilaments within the refinement mask is shown in white. (C) Deposited model (PDB 48YK): three copies of the homology model of the αβ-tubulin–OSM-3 complex (SWISS-MODEL; template, PDB 2HXF) docked as rigid bodies into the final map (transparent), with minor manual adjustments in Coot (Section 2.6), shown in the same view as (B). (D) Corrected gold-standard FSC curves of the C1, symmetrized and final (focused) maps calculated in cryoSPARC; the dotted line indicates FSC = 0.143. Scale bars, 10 nm.

**Fig. 5.**
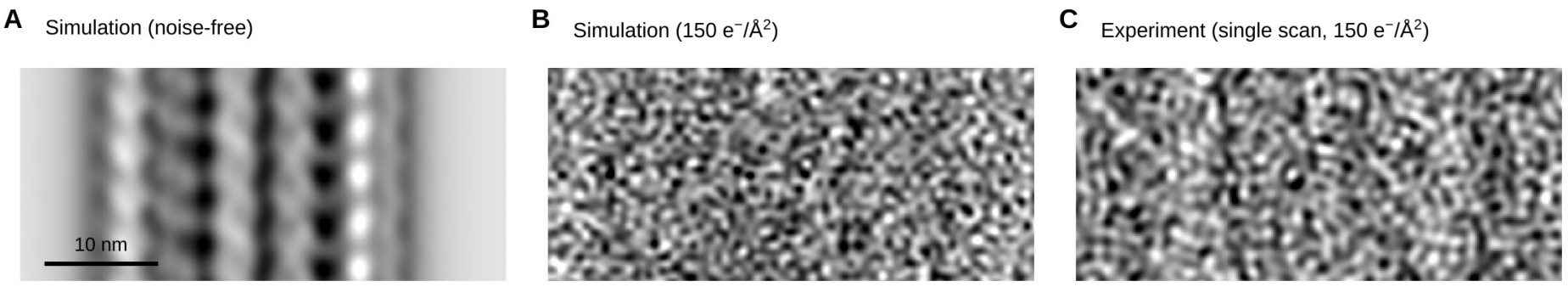
Comparison of simulated and experimental OBF-STEM images. (A) Multislice simulation of a 13-protofilament microtubule without kinesin (300 kV; convergence semi-angle, 0.9 mrad; Gaussian source of 15 Å FWHM) without noise (infinite dose). (B) The same simulation with Poisson noise corresponding to 150 e⁻/Å², shown at the same position as (A) (Section 2.7). (C) Experimental single-scan OBF-STEM image of a straightened microtubule without kinesin, from a micrograph recorded under the same conditions as Fig. 2A (pixel size, 1.22 Å; dose, ∼150 e⁻/Å²), unfiltered and displayed at the same scale. Scale bar, 10 nm.

### 3.3. Three-dimensional classification and seam-aware reconstruction

Supervised classification of the 2865 segments (321 MTs) against synthetic references of 11–16-protofilament MTs assigned 28, 118, 1200, 768, 296 and 455 segments to the 11-, 12-, 13-, 14-, 15- and 16-protofilament references, respectively (Supplementary Fig. S3A). After majority voting within each MT, 183 MTs (1784 segments) were assigned a protofilament number with a confidence of at least 75%. MTs with 13 protofilaments were the most frequent (93 MTs, 961 segments), followed by those with 14 (51 MTs) and 16 (26 MTs) protofilaments (Supplementary Fig. S3B). The 13PF segments were selected for further processing, and after refinement of the rotation angles and translations, the seam position was assigned with a confidence of at least 50% for 84 of the 93 MTs.

Local refinement of the 859 segments from these 84 MTs yielded a C1 map at a nominal resolution of 28.7 Å (FSC = 0.143) that resolved 13 protofilaments with periodic densities on the outer surface attributable to bound kinesin (Fig. 4A, D). Between 12 of the 13 pairs of adjacent protofilaments, the axial position of the ∼8.5-nm periodic kinesin densities shifted by −9.6 ± 4.8 Å (mean ± SD; positive towards the minus end), consistent with a B-type lattice, whereas between protofilaments 13 and 1 the offset was +29.5 Å, close to the value expected at the seam (the B-lattice offset plus half a dimer repeat, +33.1 Å) (Fig. 4A). Symmetry expansion over the 13 protofilaments (11,167 sub-particles) followed by local refinement yielded a symmetrized map at 19.3 Å, and focused refinement on three tubulin dimers and their bound kinesin motor domains on protofilament 7, opposite the seam (Fig. 4A), yielded the final map at 15.0 Å (0.067 Å⁻¹; Fig. 4B, D; Supplementary Fig. S4). The local resolution of the final map was similar for tubulin and kinesin (median, 18 Å; Supplementary Fig. S4C). The final map resolved the ∼4-nm tubulin monomers along the protofilament and the kinesin densities at ∼8-nm intervals on its outer surface, and three copies of the homology model of the αβ-tubulin–OSM-3 complex, docked as rigid bodies, accounted for these densities (model–map correlation coefficient within the mask, 0.55; Fig. 4C; Supplementary Table S1).

At this resolution, α- and β-tubulin could not be distinguished from their internal densities. Because one kinesin motor domain binds per αβ-tubulin dimer, predominantly contacting β-tubulin [5,36], the 8-nm periodic kinesin densities were used as landmarks. In the final map, α- and β-tubulin were assigned from the docked model, and the same relationship between the kinesin and tubulin densities was used to assign them on all protofilaments of the C1 map (Fig. 4A, B).

### 3.4. OBF signal-to-noise-ratio transfer functions

SNRTFs calculated for convergence semi-angles of 0.3–3.0 mrad are shown in Supplementary Fig. S2. For all semi-angles, the SNRTF was positive throughout the transfer band and decreased to zero at the bright-field cutoff 2*α*/*λ*. At the experimental semi-angle of 0.9 mrad, the SNRTF peaked at ∼0.043 Å⁻¹ and decreased to zero at ∼0.09 Å⁻¹ (2*α*/*λ* = 0.091 Å⁻¹). At 0.067 Å⁻¹, the spatial frequency corresponding to the FSC resolution of the final map, the SNRTF remained at approximately 60% of its maximum. The spatial frequencies of the 5.7-nm transverse and 4.3-nm axial periodicities (0.018 and 0.023 Å⁻¹) were also within the transfer range. At 0.3 and 0.5 mrad, transfer vanished above ∼0.03 and ∼0.05 Å⁻¹, respectively, so that 0.067 Å⁻¹ was not transferred. Increasing the semi-angle to 3.0 mrad shifted the SNRTF maximum toward higher spatial frequencies (∼0.14 Å⁻¹) and extended transfer to ∼0.30 Å⁻¹, but reduced transfer at low spatial frequencies; at 0.018 Å⁻¹, for example, the SNRTF at 3.0 mrad was approximately one-third of that at 0.9 mrad.

### 3.5. Comparison of experimental and simulated OBF-STEM images

The noise-free multislice simulation showed the periodic protofilament and tubulin lattice of the MT with high contrast (Fig. 5A). In an experimental single-scan image of a straightened MT without kinesin, recorded under the same conditions as Fig. 2A and displayed at the same scale, these features were largely obscured by noise (Fig. 5C). In the simulation with a 15 Å FWHM source and Poisson noise at the same dose (150 e⁻/Å²), these features were likewise obscured by noise (Fig. 5B). The ratio of wall contrast to background noise was 2.2 ± 0.3 in this simulation and 1.8 ± 0.2 in the experimental image of the MT in Fig. 2B (mean ± s.d. of 220-Å segments). In the simulated dose series, which did not include radiation damage nor vitreous ice, the ratio increased approximately as the square root of the dose, and protofilament striations became apparent in single images only at doses of ≥1000 e⁻/Å² (Supplementary Fig. S5).

## 4. Discussion

This study demonstrates that single-scan cryo-OBF-STEM images of unstained MTs in vitreous ice retain sufficient structural information for classification, averaging and seam-aware three-dimensional reconstruction. It extends the application of OBF-STEM from beam-sensitive inorganic materials to vitrified biological assemblies.

A practical advantage of OBF-STEM for SPA is that its transfer function is positive at all spatial frequencies up to the bright-field cutoff (Supplementary Fig. S2). Unlike defocused TEM images, OBF images therefore contain no contrast reversals, and reconstruction was achieved without CTF estimation or correction. This simplifies processing and removes a potential source of error.

Heterogeneity in protofilament number and the presence of the seam complicate MT reconstruction. Supervised protofilament-number classification combined with voting within each MT revealed a mixture of 11–16PF MTs and allowed selection of a homogeneous 13PF population. Because the seam locally breaks helical symmetry, imposing helical or rotational symmetry would average out seam-associated information; iterative MiRP correction followed by C1 refinement preserved this asymmetry. The regular B-lattice offsets of the kinesin densities between neighboring protofilaments, together with a single offset close to the value expected at the seam, indicate that seam positions were largely consistently assigned. Symmetry expansion followed by focused refinement on the protofilament opposite the seam then combined the signal from all 13 protofilaments of each segment and improved the resolution from 28.7 Å to 15.0 Å. The periodically bound kinesin served as a landmark for assigning α- and β-tubulin at a resolution at which the two subunits could not be distinguished directly, and this assignment was consistent with the docked model.

The SNRTF calculations place the nominal resolution of 15.0 Å in an optical-transfer context. The corresponding spatial frequency lay below the high-frequency transfer limit (∼0.09 Å⁻¹) at the experimental semi-angle, where the SNRTF was still more than half of its maximum. The achieved resolution was therefore not set by a cutoff of the theoretical OBF transfer. The SNRTF describes the signal transfer expected in an individual OBF image under the assumed optical and noise conditions, whereas the FSC reflects the entire reconstruction workflow, including the source size, finite dose, radiation damage, drift and beam-induced motion during the acquisition of each image (∼8 s), scan distortion, structural heterogeneity, the limited number of segments, alignment accuracy, and seam assignment. These factors are likely to dominate the present resolution. Among these factors, the limited dataset size and the low signal-to-noise ratio of individual segments likely contribute significantly to the current resolution limit. The substantial improvement in resolution after symmetry expansion and focused refinement suggests that further signal averaging and improved alignment could further enhance reconstruction. In addition, specimen motion and scan distortion during the relatively long single-frame acquisition may further limit the high-resolution information. Moreover, a larger convergence semi-angle extends high-frequency transfer but reduces low-frequency transfer (Supplementary Fig. S2), which provides much of the signal used to align noisy segments. Increasing the semi-angle alone would therefore not necessarily improve the reconstruction, and the optimal semi-angle should balance alignment accuracy against high-resolution transfer.

The electron dose used here (∼150 e⁻/Å²) is higher than the total dose typically used in TEM-based cryo-EM (40–50 e⁻/Å²). This dose was chosen to obtain sufficient contrast in single-scan images and was set as high as possible within the range in which the periodic structure of MTs was retained (Section 3.1). Unlike parallel-beam TEM, however, STEM delivers the dose sequentially in space and time, and previous studies of beam-sensitive materials have shown that scan order and dose fractionation can alter radiation damage even at the same total dose and dose rate [37–39]. In addition, radiation damage degrades high-resolution information first, so the relatively low resolution targeted here is expected to be less sensitive to the total dose. Although only a conventional raster scan was used, the equatorial reflections of MTs were retained up to a cumulative dose of ∼170 e⁻/Å² but were lost upon further scanning (Supplementary Fig. S1), and single-scan images recorded at ∼150 e⁻/Å² retained sufficient information for three-dimensional reconstruction. These observations indicate that radiation damage in cryo-STEM should be evaluated in terms of the spatiotemporal delivery of the dose as well as the total dose.

The multislice simulations reproduced the main periodic features of the MT and confirmed that the OBF contrast observed experimentally arises from the protofilament and tubulin lattice. With a 15 Å FWHM source, the dose-matched simulation reproduced the wall contrast-to-noise ratio of the experimental image to within ∼20% (Fig. 5B; Supplementary Fig. S5B), suggesting that counting noise arising from the finite number of electrons is the major contributor to single-scan image noise. This estimation depends on the assumed effective source size, and because vitreous ice was not modeled, the comparison does not quantify ice-induced scattering or background. The simulated dose series further indicates that protofilament-level detail becomes visible in single images only at doses several times higher than ∼170 e⁻/Å², the cumulative dose up to which the equatorial reflections were retained upon repeated scanning (Supplementary Fig. S1), underscoring the need to average many segments, as in SPA.

The present study has limitations: the dataset was small; each micrograph was recorded as a single frame without motion correction. Multi-frame acquisition with drift correction, optimized scan patterns, dwell times and dose fractionation, and larger automatically collected datasets are expected to improve the resolution. Because OBF-STEM with a segmented detector produces compact datasets and allows real-time linear reconstruction, it is well suited to the high-throughput acquisition required for SPA. Furthermore, STEM’s compatibility with simultaneous multi-signal acquisition and with EDS and EELS offers a route to combine cryogenic structural imaging with compositional or electronic-state information from the same region.

## 5. Conclusions

Cryogenic OBF-STEM can be used for direct imaging and three-dimensional structural analysis of unstained MTs and kinesin–MT complexes embedded in vitreous ice. Single-scan images showed the transverse periodicity of the projected protofilaments; two-dimensional class averages resolved the ∼4-nm monomer and ∼8-nm kinesin repeats; seam-preserving refinement of 859 segments without CTF correction located the seam. Symmetry expansion followed by focused refinement produced a map at a nominal resolution of 15.0 Å, into which atomic models of tubulin and the kinesin motor domain could be docked. These results demonstrate the potential of OBF-STEM as a computationally efficient complementary platform for cryogenic structural analysis of biological specimens.

## CRediT authorship contribution statement

**Satoko Toyama:** Conceptualization, Investigation, Formal analysis, Visualization, Writing – original draft. **Xuguang Jiang:** Investigation, Methodology, Formal analysis, Writing – review and editing. **Yuya Asano:** Investigation, Formal analysis, Writing – review and editing. **Takehito Seki:** Methodology, Funding acquisition, Supervision. **Masahide Kikkawa:** Supervision, Funding acquisition, Writing – review and editing. **Naoya Shibata:** Conceptualization, Supervision, Funding acquisition, Writing – review and editing.

## Data availability

The final map of the kinesin-decorated microtubule, together with its half-maps, refinement mask and unfiltered map and with the C1 and symmetrized maps as additional maps, has been deposited in the Electron Microscopy Data Bank (EMDB: EMD-85594) [40], and the docked atomic model has been deposited in the Protein Data Bank (PDB: 48YK) [41]. The OBF-STEM micrographs and the raw segment images recorded by the SAAF Octa detector have been deposited in the Electron Microscopy Public Image Archive (EMPIAR: EMPIAR-14200) [42]. The scripts used for map analysis and figure preparation are available from the corresponding authors upon reasonable request.

## Acknowledgements

We thank Dr. Akiho Nakamura, Dr. Yuhiro Segawa and Dr. Yuji Kohno (JEOL Ltd.) for technical assistance with setting up OBF-STEM on the CRYO ARM 300 II microscope.

## Supplementary figures

**Fig. S1.**
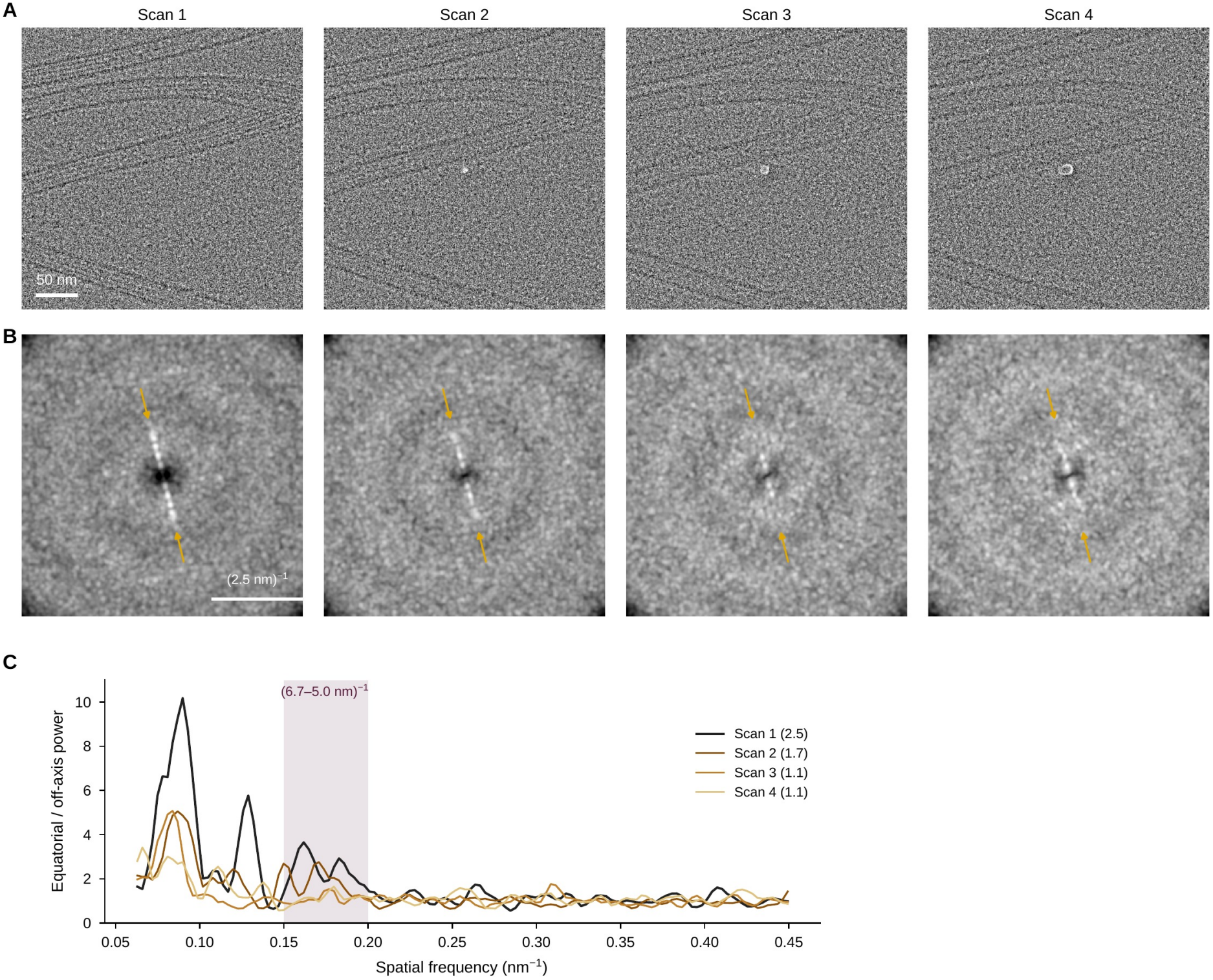
Radiation damage to microtubules without kinesin upon repeated scanning of the same area. (A) Four consecutive scans of the same area (pixel size, 1.63 Å; ∼85 e⁻/Å² per scan; cumulative doses of ∼85, 170, 255 and 340 e⁻/Å²), low-pass filtered to 15 Å for display. The feature at the center of the field in scans 2–4 is caused by the probe stopping briefly at the field center after each scan. Scale bar, 50 nm. (B) Corresponding power spectra, displayed on a logarithmic scale; arrows indicate the positions of the equatorial reflections at (5.8 nm)^−1^. Scale bar, (2.5 nm)^−1^. (C) Power along the equatorial direction divided by the power at the same spatial frequencies in other directions, for the first to fourth scans; the shaded band indicates (6.7–5.0 nm)^−1^, and the values in parentheses are the ratios of the band-averaged power (Section 2.5).

**Fig. S2.**
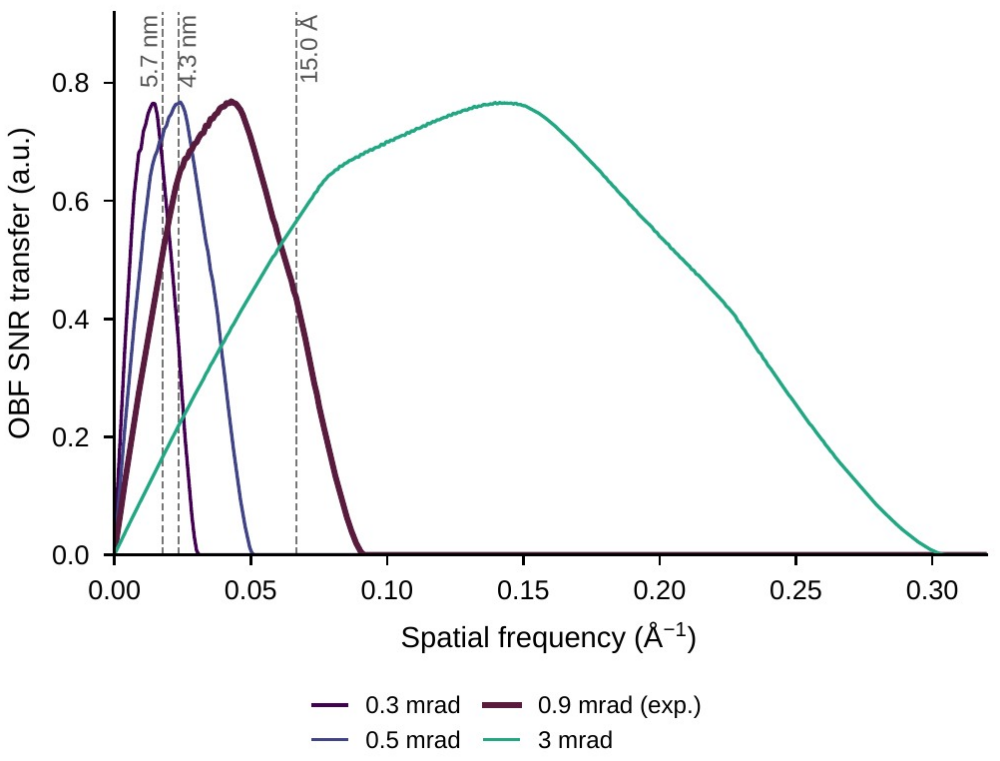
Radially averaged OBF SNR transfer functions calculated for convergence semi-angles of 0.3, 0.5, 0.9 (experimental, bold) and 3.0 mrad at 300 kV. The transfer is positive at all spatial frequencies up to the bright-field cutoff 2*α*/*λ*. Dashed lines indicate the spatial frequencies of the 5.7-nm transverse and 4.3-nm axial periodicities and of the FSC resolution.

**Fig. S3.**
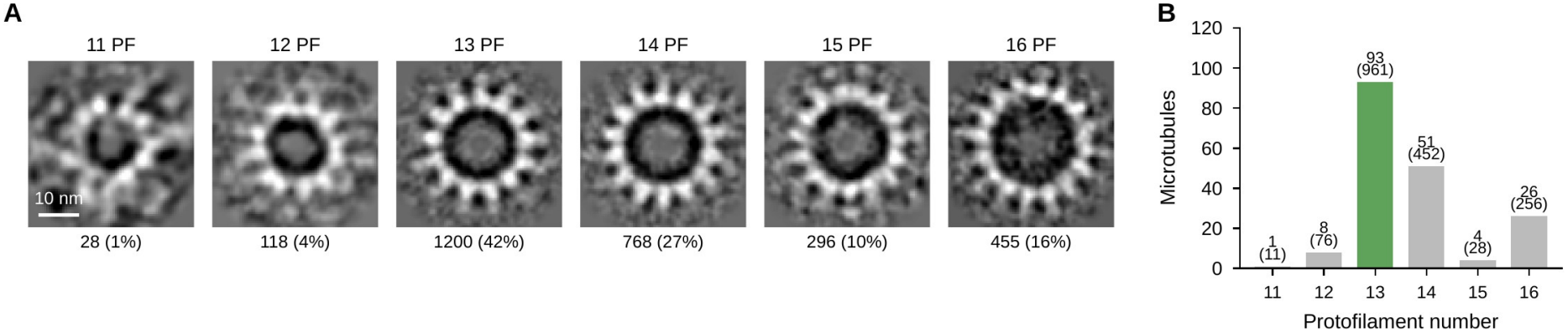
Protofilament-number sorting of kinesin-decorated microtubules. (A) Central cross-sections (averaged over ±4 nm along the axis) of the six classes obtained by supervised three-dimensional classification of 2865 segments against synthetic 11–16-protofilament references, with the number (percentage) of segments in each class. Scale bar, 10 nm. (B) Number of microtubules (number of segments in parentheses) assigned to each protofilament number by majority voting within each microtubule (confidence ≥75%). The 13PF microtubules (green) were used for further processing.

**Fig. S4.**
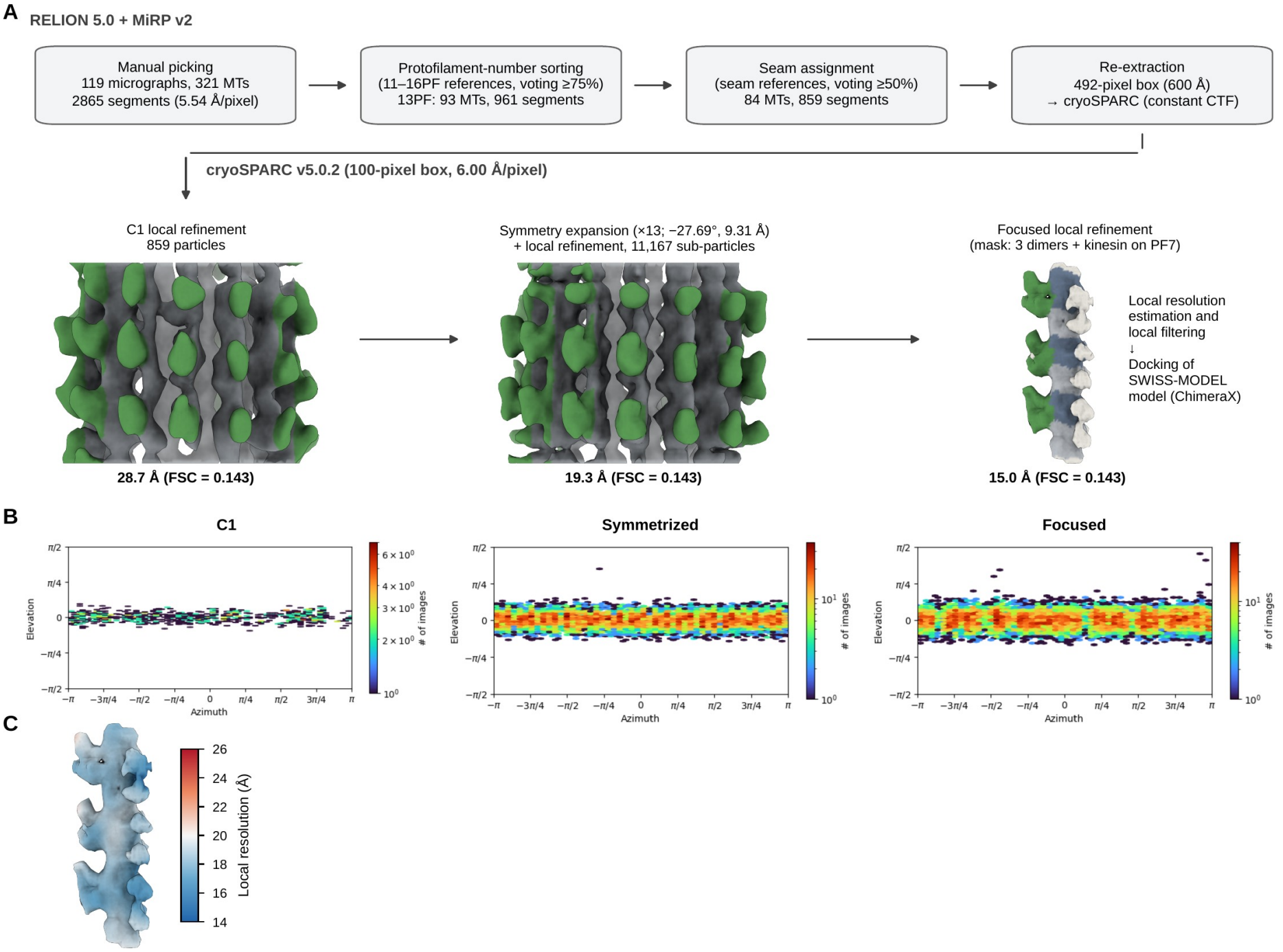
Image processing of kinesin-decorated microtubules. (A) Processing workflow in RELION 5.0 with MiRP v2 and in cryoSPARC v5.0.2. The C1 and symmetrized maps are viewed from the outside of protofilament 7 with the plus end up (contour levels, 0.33 and 0.32), and the final map as in Fig. 4B; densities more than 13.6 nm from the helical axis are colored green. Resolutions are from the corrected gold-standard FSC at 0.143 (Fig. 4D). (B) Viewing-direction distributions of the C1, symmetrized and focused refinements, as output by cryoSPARC. (C) Final map colored by the local resolution estimated in cryoSPARC, viewed as in Fig. 4B.

**Fig. S5.**
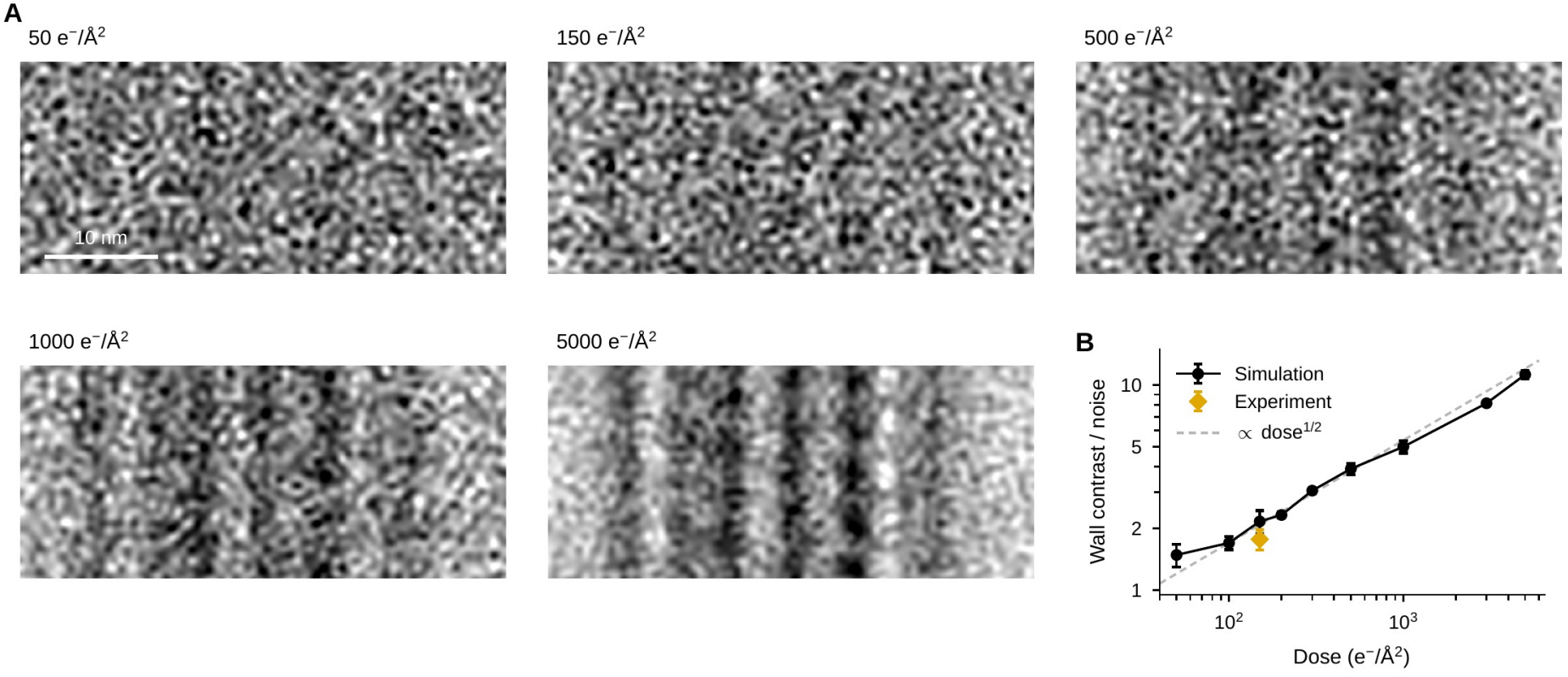
Dose dependence of simulated OBF-STEM images. (A) Simulated OBF-STEM images of the 13-protofilament microtubule without kinesin with a 15 Å FWHM source and Poisson noise corresponding to 50, 150, 500, 1000 and 5000 e⁻/Å², unfiltered and shown at the same position and scale as Fig. 5A, B. Scale bar, 10 nm. (B) Ratio of microtubule wall contrast to background noise (Section 2.7) as a function of dose for the simulation (black; mean ± s.d. of three 220-Å segments) and for the experimental microtubule in Fig. 2B at ∼150 e⁻/Å² (orange; five segments). The dashed line is proportional to the square root of the dose, fitted to the simulation.

---

**Table S1.** Cryo-STEM data collection, image processing, model building and validation statistics.

| **Data collection** |  |
|---|---|
| Microscope | CRYO ARM 300 II (JEOL) |
| Imaging mode; detector | OBF-STEM; eight-segment SAAF Octa |
| Accelerating voltage (kV) | 300 |
| Convergence semi-angle (mrad) | 0.9 |
| Spherical aberration coefficient (mm) | 2.7 |
| Probe current (pA) | ~18 |
| Dwell time (µs/pixel) | 2 |
| Pixel size (Å) | 1.22 |
| Image size (pixels) | 2048 × 2048 |
| Electron exposure (e<sup>−</sup>/Å<sup>2</sup>) | ~150 (single scan) |
| Probe focus | In focus |
| Depth of field, λ/α<sup>2</sup> (µm) | ~2.4 |
| Micrographs used | 119 |
| **Image processing** |  |
| Software | RELION 5.0, MiRP v2, cryoSPARC v5.0.2 |
| CTF correction | None |
| Microtubules/segments picked | 321/2865 |
| 13PF microtubules/segments with assigned seam | 84/859 |
| Sub-particles after symmetry expansion | 11,167 |
| Final pixel size (Å); box size (pixels) | 6.00; 100 |
| Symmetry imposed | C1 (symmetry expansion over 13 protofilaments) |
| Map resolution, FSC = 0.143 (Å) |  |
| C1 map | 28.7 |
| Symmetrized map | 19.3 |
| Final (focused) map | 15.0 |
| Local resolution, final map (Å) | 16.6–19.5 (5th–95th percentile) |
| Map sharpening | Local filtering (cryoSPARC) |
| **Model building and validation** |  |
| Initial model | SWISS-MODEL (template, PDB 2HXF) |
| Fitting | Rigid-body docking (ChimeraX), minor manual adjustments (Coot) |
| Non-hydrogen atoms | 27,784 |
| Protein residues | 3,537 |
| Ligands | GTP, 3; GDP, 3; AMP-PNP, 3; Mg<sup>2+</sup>, 3; paclitaxel, 3 |
| Model–map correlation coefficient (mask) | 0.55 |
| R.m.s. deviations |  |
| Bond lengths (Å) | 0.006 |
| Bond angles (°) | 1.139 |
| MolProbity score | 2.30 |
| Clashscore | 25.56 |
| Poor rotamers (%) | 0.31 |
| Ramachandran plot (%) |  |
| Favored | 94.02 |
| Allowed | 5.61 |
| Outliers | 0.37 |
| **Deposition** |  |
| EMDB; PDB | EMD-85594; 48YK |

